# Beyond ESX-1 and PDIM: host response via interferon-stimulated genes acts against phagosomal membrane disruption by *Mycobacterium tuberculosis*

**DOI:** 10.64898/2026.12.16.774268

**Authors:** Marc Settelen, Noémie Kempf, Laetitia Camard, Nassim Mahtal, Mickael Orgeur, Anne Danckaert, Nathalie Aulner, Agnès Zettor, Jeanne Chiaravalli, Chrisitan Chalut, Alexandre Grassart, Priscille Brodin, Roland Brosch, Roxane Simeone

**Affiliations:** Institut Pasteur, Université Paris Cité, Unit for Integrated Mycobacterial Pathogenomics, CNRS UMR 6047, Microbiology Department, Paris F-75015, France; Institut Pasteur, Université Paris Cité, Technology Direction Photonic BioImaging Unit (UtechS PBI), Paris, France, 25-28 rue du Docteur Roux, 75015 Paris, France; Institut Pasteur, Université Paris Cité, Immunoregulation Unit, Department of Immunology, Paris, France; Institut Pasteur, Université Paris Cité, Chemogenomic and Biological Screening Core Facility, CNRS, UMR 3523, C2RT Paris, France; Univ Toulouse, CNRS, IPBS, Toulouse, France; Univ. Lille, CNRS, INSERM, CHU Lille, Institut Pasteur de Lille, U1019 - UMR 9017 - CIIL - Center for Infection and Immunity of Lille, F-59000, Lille, France; Université Lyon 1, ENS de Lyon, CNRS, INSERM, CIRI, UMR 5308, UMR S1111, Lyon, France

## Abstract

Phagosomal membrane damage (PMD) is a critical event in the intracellular life of *Mycobacterium tuberculosis* (Mtb), enabling cytosolic access and triggering host immune responses. While the bacterial factors ESX-1 and PDIM are characterized as cooperative drivers of PMD, the host factors that regulate or counteract this process remain poorly defined. Here, we combined transcriptomic profiling with a targeted siRNA functional screen to identify host factors involved in PMD during Mtb infection of human monocyte-derived macrophages (hMDMs). RNA-sequencing of hMDMs infected with Mtb H37Rv or isogenic mutants deficient in ESX-1, PDIM, or both, revealed that full activation of the macrophage transcriptional program, and particularly the interferon pathway, requires the cooperative activity of ESX-1 and PDIM. A subsequent siRNA screen coupled with high-content galectin-3 imaging validated 72 host factors whose silencing reproducibly increased PMD upon infection with WT. Our findings demonstrate that activation of interferon stimulated genes (ISGs) is not merely a downstream consequence of PMD but that ISGs function as cellular effectors that act against PMD induced by Mtb. This finding points to a previously unrecognized feedback mechanism in which the interferon response actively contributes to the containment of mycobacterial cytosolic access.

## Introduction

*Mycobacterium tuberculosis* (Mtb), the etiological agent of tuberculosis (TB), remains the leading cause of mortality from a single infectious agent worldwide (WHO, 2025) despite the wide use of the BCG vaccine, which acts mainly against disseminated forms of childhood TB but less efficiently against pulmonary TB in adolescents and adults, and anti-TB chemotherapies, which require prolonged and burdensome multidrug regimens. The high therapeutic constraints contribute to patient non-compliance, disease relapse, and the progressive emergence of multidrug-resistant (MDR) and extensively drug-resistant (XDR) Mtb strains. The escalating burden of drug-resistant TB represents a major global health threat, underscoring the urgent need for novel vaccine candidates and alternative treatment strategies. A comprehensive understanding of the molecular mechanisms governing host–pathogen interactions are therefore essential to identify novel cellular targets and inform the rational design of next-generation anti-tubercular interventions.

Mtb is transmitted via the inhalation of aerosolized droplets expelled by individuals with active pulmonary disease. Following deposition within the distal airways, bacilli reach the alveoli, the structural and functional units of the respiratory system, which are lined by type I and type II epithelial cells and patrolled by resident immune cells, including alveolar macrophages, dendritic cells, and neutrophils (Lerner et al., 2015). Upon phagocytosis, Mtb employs a multifaceted arsenal to subvert host antimicrobial defences and establish its intracellular replicative niche. Notably, Mtb can persist and replicate within phagocytes through several key strategies: (i) inhibition of phagosome–lysosome fusion, (ii) manipulation of host cell death pathways, and (iii) translocation into the host cytosol (Queval et al., 2017).

Cytosolic access is a critical step in the intracellular life of Mtb, with profound consequences for both bacterial behaviour and host immune responses (Simeone et al., 2021). This event triggers: (i) the induction of type I interferon production, (ii) activation of the inflammasome, (iii) stimulation of autophagy, and (iv) the onset of host cell death (Simeone et al., 2012). The first mycobacterial element to be associated with cytosolic access of Mtb was the ESX-1 type VII secretion system that transports key virulence effectors, including the Early Secretory Antigenic Target of 6 kDa (ESAT-6) towards the outside of the mycobacterial cell. Its implication in phagosomal rupture was first proposed by cryo-electron microscopical studies showing that wild-type (WT) Mtb, but not the ESX-1-deficient BCG, translocated to the host cytosol (van der Wel et al., 2007). These results were further confirmed and extended by a study that used an innovative Förster Resonance Energy Transfer (FRET)-based reporter assay for detection of ESX-1 mediated phagosomal membrane rupture in Mtb-infected macrophages (Simeone et al., 2012). Moreover, the use of this FRET assay combined with immunostaining of galectin-3 (Gal-3), a sensitive marker of phagosomal membrane damage, in a human primary macrophage infection model, led to the identification of a second mycobacterial factor required for triggering phagosomal rupture: the extractible cell wall lipids phthiocerol dimycocerosates (PDIM) This work established that ESAT-6 and PDIM act synergistically to induce phagosomal membrane damage (PMD) during Mtb infection (Augenstreich et al., 2017), a finding that was confirmed by complementary research projects (Barczak et al., 2017; Quigley et al., 2017).

In contrast to the well-characterized mycobacterial elements, the host factors that regulate or facilitate phagosomal egress of Mtb remain poorly defined. However, an earlier study employing a FRET-based flow cytometry approach demonstrated that macrophages encoding a non-functional version of the Natural Resistance-Associated Macrophage Protein 1 (Nramp1), which represents a divalent cation transporter involved in phagosomal acidification, exhibited altered PMD dynamics. The same study revealed that phagosomal rupture might occur already at early stages of infection (Simeone et al., 2015). More recently, the gene encoding Vacuolar Protein Sorting 18 (*VPS18*) was shown to be required for the maintenance of phagosomal membrane integrity in Mtb-infected cells (Jani et al., 2025). Similarly, a study using induced pluripotent stem cell-derived macrophages (iPSDMs) infected with Mtb demonstrated that stress granules assemble at the phagosomal membrane and mediate repair alongside the ESCRT machinery (Bussi et al., 2023). Phagosomal membrane damage is thus a dynamic process, impacted by both the action of Mtb-induced damage and the repair mechanisms of the host cell. To identify potential host factors involved in PMD, we first performed transcriptional studies involving selected RT-qPCR experiments and large-scale RNA-sequencing (RNA-seq) of human monocyte-derived macrophages (hMDMs) infected with WT Mtb or PMD-deficient Mtb strains, allowing us to define the transcriptional landscape associated with distinct combinations of ESX-1 and PDIM functions. Second, we conducted a targeted siRNA functional screen using a galectin-3 recruitment assay to monitor PMD in infected hMDMs, enabling the identification of host genes whose silencing alters PMD induction. These complementary approaches allowed us to uncover a network of host factors that are both transcriptionally responsive to PMD-competent infection and functionally required for efficient PMD protection, with a prominent enrichment for interferon-stimulated genes, suggesting that the interferon response is not simply a downstream consequence of PMD but functionally feeds back to regulate this process.

## Results

### ESX-1 and PDIM shape the global transcriptional response of macrophages to Mtb infection

RT-qPCR analysis of hMDM infected for 24h with Mtb H37Rv or isogenic mutants revealed that WT Mtb induced an upregulation of *CGAS* and *ISG15*, while ESX-1- and PDIM-deficient strains showed progressively reduced expression (Figure S1). These preliminary results suggest that both ESX-1 and PDIM are required for full induction of the type I IFN pathway.

Considering the link between PMD and both type I IFN and ISG induction, we hypothesized that differences in gene induction would reflect the differential ability of each strain to induce PMD. To explore the transcriptional response upon infection with Mtb and the PMD-deficient strains in more detail, we performed RNA-sequencing on infected hMDM that were obtained from 6 different healthy donors (3 females and 3 males). hMDM were infected with our collection of recombinant strains at MOI of 5 and at 24h p.i, RNA was extracted and used for bulk RNA sequencing followed by subsequent differential expression analysis.

Principal-component analysis (PCA) revealed that the variance between samples was associated mainly with infection condition and captured donor variability (Figure 1A). The first principal component captured variation associated with infection conditions and donors, accounting for 47.6% of the variance (Figure 1A). Moreover, the second component captured the donor sex effect (Figure S2) and accounted for 14.5% of the variance observed. Given that sex influences TB incidence (WHO, TB and gender, 2024), we investigated whether donor sex affected the transcriptional response of corresponding hMDMs to infection. However, after normalization of the various parameters, this analysis showed no significant differences in the transcriptomic responses to infection between macrophages from male and female donors (Figure S2).

**Figure 1.**
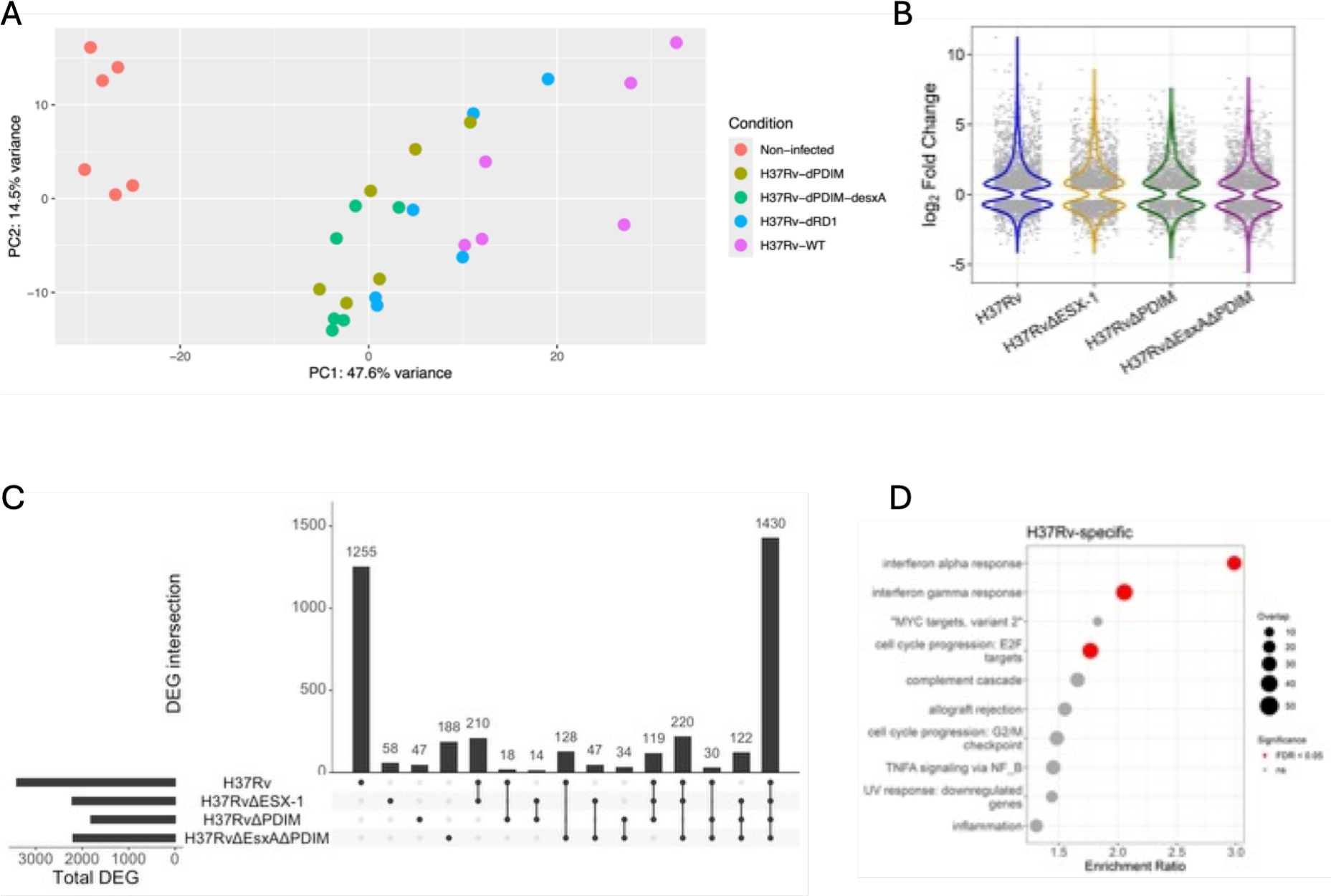
Differential expression analysis of Mtb-infected hMDMs identifies shared and strain-specific DEGs of varying magnitude. **(A)** hMDMs were infected for 24 h at an MOI of 5 before bulk RNA-seq. PCA of RNA-seq (DESeq2). Principal-component analysis of host cell transcriptional responses upon infection with different strains. Each condition is represented by colored dots **(B)** Violin plot representing the log2 fold changes of the DEGs obtained after infection with the specified strain. Each dot corresponds to a DEG. **(C)** UpSet plot of the sets of DEGs showing the number of genes in each intersection. (n=6) **(D)** Over-representation analysis of DEG specific to H37Rv

Then, differential gene expression analysis was performed to explore the transcriptomic responses of hMDMs upon infection with each strain by comparing each infection condition to the uninfected control. By this approach, 3410 differently expressed genes (DEG) were found as induced upon infection with WT Mtb, whereas the absence of ESX-1 or PDIM reduced this response to 2220 DEG, or 1814 DEG, respectively. The double mutant showed 2199 DEG (Table 1).

**Table 1.** Number of differentially expressed genes upon infection with different strains hMDMs were infected for 24 h at an MOI of 5 before bulk RNA-seq. Differential gene expression analysis was performed for each infection condition versus the uninfected control, e.g., the H37Rv versus uninfected comparison is referred to as “H37Rv”. The number of upregulated, downregulated and total differentially expressed genes are indicated. (n = 6, DESeq2, adjusted p-value < 0.05, log₂ fold-change threshold = 0.25, Base Mean ≥1).

|  | **H37Rv** | **H37RvΔESX-1** | **H37RvΔPDIM** | **H37RvΔEsxAΔPDIM** |
|---|---|---|---|---|
| **Upregulated** | 1982 | 1256 | 990 | 1199 |
| **Downregulated** | 1428 | 964 | 824 | 1000 |
| **Total** | 3410 | 2220 | 1814 | 2199 |

We then investigated whether the magnitude of the effect on the transcriptome of hMDMs was strain dependent. The distribution of the log2 fold changes of the DEGs per strain demonstrated that WT H37Rv induced the strongest effect on DEGs, however, the magnitude of the effect upon infection with the different mutant strains did not show major differences (Figure 1B). To identify shared and specific targets, we compared the genes regulated by each infection condition. In total, 3920 DEG were identified (Figure 1C). Among them, 1548 were specific to a single condition of infection. 1255 genes were specifically regulated by infection with WT H37Rv, whereas this was only the case for a few genes in any of the PMD-deficient strains, emphasizing the synergy of ESX-1 and PDIM to activate the macrophage transcriptional response. Finally, among the mutant-specific genes, 188 were regulated upon infection with H37RvΔEsxAΔPDIM, compared with 58 and 47 for H37RvΔESX-1 and H37RvΔPDIM, respectively, suggesting that the combined deletion elicits a distinct transcriptional response than the individual deletion mutants. Moreover, these results suggest that full activation of the macrophage transcriptional program requires the cooperative activity of ESX-1 and PDIM. To further delineate the distinct macrophage transcriptional responses to each strain, we performed over-representation analysis (ORA) of the strain-specific genes using the MSigDB Hallmark gene sets (Figure 1D). With the 1255 genes specific to Mtb H37Rv, we found a significant enrichment of the interferon α and interferon γ response pathways, and cell-cycle progression: E2F targets (Figure 1D). However, this analysis did not identify any significant enrichment for the mutant strains (Figure S3), which could be due to the limited number of genes specific to these strains.

This global transcriptomic analysis demonstrates that ESX-1 and PDIM act cooperatively to induce the full activation of the macrophage transcriptional program in response to Mtb infection. These results reinforce the hypothesis that the optimal induction of the type I IFN response relies on the synergistic activity of ESX-1 and PDIM.

### Immune pathways induced by H37Rv and PMD-deficient strains

To gain insights into the genes regulated after infection with the different strains, we performed gene-set enrichment analysis (GSEA) using the MSigDB Hallmark gene set collection. Infection with all strains strongly enriched immune response–related pathways, including inflammation, IL6–STAT3 signaling during the acute phase response, and TNFA signaling via NF-κB, indicating that each strain elicited a robust inflammatory response (Figure 2A). Pro-inflammatory effectors, such as *TNF* and *IL-18* were upregulated in all conditions, with the highest level observed for WT H37Rv (Figure 2B).

**Figure 2.**
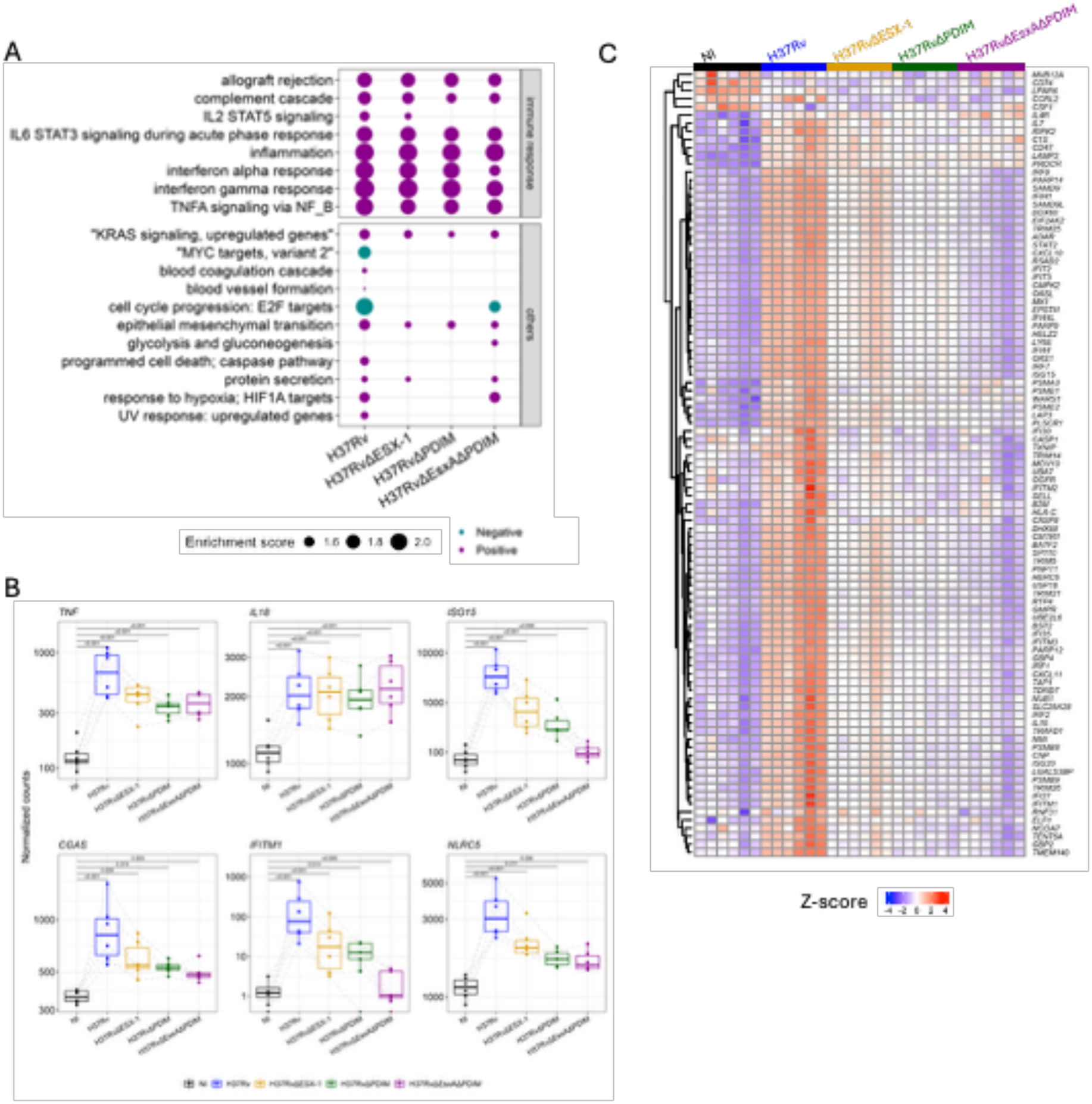
GSEA reveals immune pathway enrichment during infection with different Mtb strains. **(A)** Gene-set enrichment analysis (GSEA) was performed on the ranked differential analysis results for each strain using the MSigDB Hallmark gene set collection. Significant enrichment was defined as FDR < 0.05. Bubble charts represent the normalized enrichment score for the indicated pathways for each strain. Dots correspond to statistically significant enrichment, dot size represents the absolute normalized enrichment score, and color indicates positive (purple) or negative (cyan) enrichment. **(B)** Boxplots of normalized counts for the indicated genes (DESeq2, adjusted p-value for differential expression compared to the uninfected conditions are indicated). **(C)** Heatmap of the genes from the Hallmark “interferon alpha response” pathway. Row z-scores of transformed counts. Samples are grouped by infection condition, indicated on top.

The interferon alpha response pathway was significantly and positively enriched in all conditions, but with a lower enrichment score for H37RvΔEsxAΔPDIM (Figure 2A; Table S1). Genes belonging to this pathway, represented in Figure 2C, were strongly upregulated upon infection with WT H37Rv, whereas their induction was substantially reduced or absent in infections with the mutant strains, most notably the double mutant. Similarly, the interferon gamma response pathway was significantly and positively enriched in all conditions, again with the lowest enrichment score for H37RvΔEsxAΔPDIM (Figure 2A; Table S1), and the expression of its genes largely followed the same pattern (Figure S1). Of note, some genes of the interferon gamma pathway were upregulated upon infection with all the strains. (Figure S4). Together, these results indicate activation of interferon response pathways upon infection with WT H37Rv. Consistently, several interferon-stimulated genes exhibited the same expression pattern: *IFITM3* (interferon alpha response gene set), *NLRC3* (interferon gamma response gene set), and *ISG15* (both gene sets) were strongly upregulated upon infection with WT H37Rv and were weakly or not induced by the mutant strains (Figure 2B). Finally, consistent with our RT-qPCR results (Figures S1).

Altogether, these data demonstrate that ESX-1 and PDIM are jointly required for full activation of the IFN pathway in Mtb-infected human macrophages, a phenomenon that seems to be directly linked to the induction of PMD.

### H37RvΔEsxAΔPDIM lacks the ability to induce PMD

To verify whether H37RvΔEsxAΔPDIM induced PMD, we performed a galectin-3 immunofluorescence assay on hMDM infected with either WT H37Rv or H37RvΔEsxAΔPDIM. Galectin-3 is an intracellular lectin, which is recruited and accumulates in *puncta* in the vicinity of damaged vacuoles. This method has been successfully used to monitor phagosomal membrane damage induced by Mtb (Augenstreich et al., 2017; Wong & Jacobs, 2011). We generated hMDM from 5 donors and infected them either with WT H37Rv expressing a DsRed protein (H37Rv:DsRed) or H37RvΔEsxAΔPDIM expressing a DsRed protein (H37RvΔEsxAΔPDIM:DsRed) for 24 h at a MOI of 10, followed by fixation, immunostaining and fluorescent image acquisition (Figure 3A). We observed a significant difference in galectin-3 accumulation in cells infected with H37Rv:DsRed (median=27.68%) compared to those infected with H37RvΔEsxAΔPDIM:DsRed (median=2.65%). Due to the almost complete absence of galectin-3 accumulation upon infection with H37RvΔEsxAΔPDIM:DsRed, we concluded that H37RvΔEsxAΔPDIM lacks the ability to induce PMD (Figure 3B).

**Figure 3.**
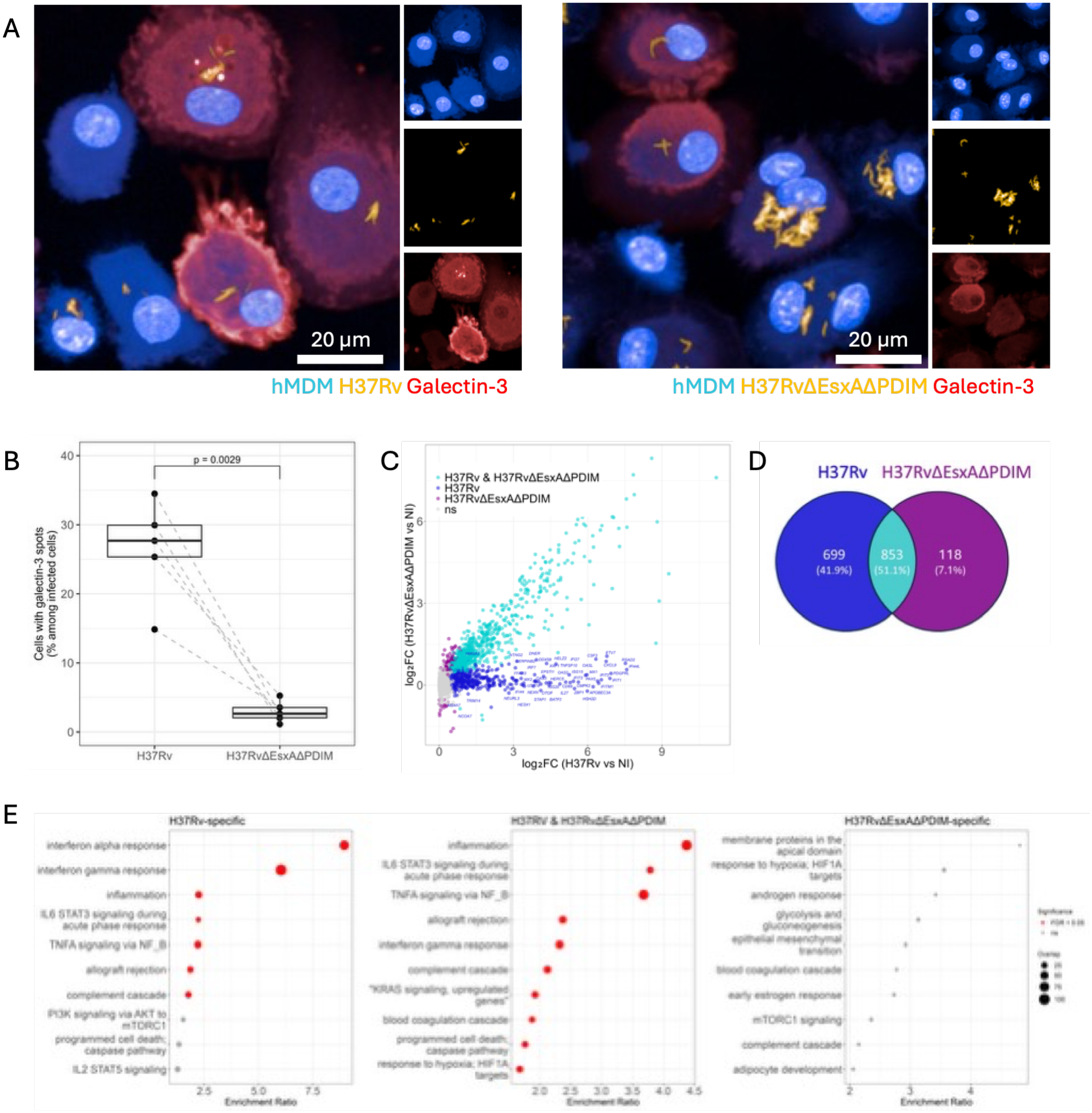
EsxA and PDIM contribute to phagosomal membrane rupture and shape the macrophage transcriptional response to Mb infection. **(A)** Representative confocal images of endogenous Galectin-3 localization in hMDMs infected with H37Rv:DsRed or H37RvΔEsxAΔPDIM:DsRed. Images show nuclear and cytoplasmic staining (blue), Galectin-3 (red), and bacteria (yellow). Scale bars: 10 µm. Images were acquired at 20x magnification and zoomed in to show Galectin-3 puncta. **(B)** Box plot showing the percentage of infected cells displaying Galectin-3 spots upon infection with the indicated strains. Results were obtained from automated quantification and the median per donor is shown. Data were combined from two independent experiments. Each dot represents an individual donor. Differences between strains were evaluated using a paired t-test; the p-value is indicated. **(C)** Scatterplot of changes in gene expression (log₂fold change, x-axis: H37Rv vs NI, y axis: H37RvΔEsxAΔPDIM vs NI). Each dot corresponds to a differentially expressed gene.(Dark blue: H37Rv vs NI, purple: H37RvΔEsxAΔPDIM vs NI, light blue: upregulated in both H37Rv vs NI and H37RvΔEsxAΔPDIM vs NI, gray: non-significant (ns). n = 6, DESeq2, adjusted p-value ≤ 0.05, Base Mean > 10. **(D)** Venn diagram representing the upregulated genes upon infection with H37Rv and with H37RvΔEsxAΔPDIM. (protein-coding genes only) **(E)** Over-representation analysis (ORA) was performed using the Gene Ontology Biological Process database on H37Rv-specific upregulated genes, genes common to H37Rv and H37RvΔEsxAΔPDIM or H37RvΔEsxAΔPDIM-specific genes. Red Dots correspond to statistically significant enrichment (FDR < 0.05).

### Gene expression pattern upon infection with WT H37Rv and H37RvΔEsxAΔPDIM

Next, we hypothesized that genes which were upregulated only upon infection with WT H37Rv but not with H37RvΔEsxAΔPDIM might be involved in PMD. To investigate this hypothesis, we analysed the obtained RNA-seq data to identify genes exhibiting such an expression pattern and decided to focus on protein-coding genes. We compared DEGs and their corresponding fold-changes after infection with WT H37Rv and H37RvΔEsxAΔPDIM (Figure 3C). A total of 853 genes were found upregulated under both conditions, reflecting a shared response to infection. In contrast, 118 genes were specific to H37RvΔEsxAΔPDIM, and 699 were specific to WT H37Rv, Figure 3D). These genes are hereafter referred to as H37RvΔEsxAΔPDIM-specific and WT H37Rv-specific upregulated genes, respectively. The 699 genes were thus considered as induced by a PMD-competent strain.

To better understand the biological significance of these 699 WT H37Rv-specific upregulated genes, we performed over-representation analysis (ORA) using the Hallmark database. WT H37Rv-specific upregulated genes were notably significantly enriched for pathways related to interferon alpha response and interferon gamma response (Figure 3E). In contrast, these interferon-related pathways were not enriched in H37RvΔEsxAΔPDIM specific genes (Figure 3E). Of note, enrichment of certain genes involved in the interferon gamma response was also seen in the two ESX-1 and PDIM deletion strains (Figure 3E). This enrichment was however driven by the genes of the interferon gamma response pathway upregulated upon infection with all strains as described above (Figure S4).

Altogether, these results strengthen our hypothesis that genes induced solely upon infection with WT H37Rv but not with H37RvΔEsxAΔPDIM, are likely be involved in PMD.

### Low-throughput siRNA screen based on the galectin-3 assay and high-content imaging

Given that RNA-seq analysis identified genes putatively involved in PMD (Figure 3D), we performed an additional screening approach to identify among the 699 genes those that are phenotypically involved in the induction of the PMD. However, before that, an additional down-selection step was introduced, which consisted of ranking concerned genes by their WT H37Rv fold change in descending order, selecting genes with a base mean above 10, and excluding genes already associated with certain functions. Under these conditions, a list of 280 genes was selected as the screening library (Table S2).

To evaluate the putative involvement of the 280 host genes in PMD, a low throughput siRNA screen was set up, which was based on an immunofluorescence (IF) readout and high-content screening. Briefly, we generated hMDM from the blood of healthy donors, and these cells were then transfected with siRNAs for 2 days. hMDM were infected with Mtb on the third day at an MOI of 10 for 24 h before fixation, IF and fluorescent image acquisition (figure S5A, 4A). The potential effect of host factors on PMD was assessed using the Gal-3 immunostaining assay, as described previously (Augenstreich et al., 2017). Image analysis was automated, using a script developed for the galectin-3 assay. Hit selection and quality control was then performed using the Strictly Standardized Mean Difference (SSMD) parameter using median and median absolute deviations, SSMD*, instead of the classical mean and standard deviation. (Zhang et al., 2011). SSMD* values were calculated for each siRNA from the Galectin-3 immunostaining assay. An increase in PMD resulted in a largely positive value of SSMD*, whereas a decrease in PMD resulted in a largely negative value of SSMD*. An siRNA was considered a hit when its |SSMD*| was ≥ 2. A primary screening was performed and identified 92 host factors whose corresponding siRNAs showed an SSMD* value ≥ 2 (Figure S5). To validate the 92 hits from the primary screen and confirm their reproducibility, a confirmatory screen was performed, using a similar experimental design to that of the primary screen. In addition, we compared the effects of the proposed candidate genes on PMD in infection experiments involving H37Rv:DsRed and H37RvΔEsxAΔPDIM:DsRed (figure 4A). In this confirmatory screening context, the SSMD* value for a given siRNA reflects the magnitude of the gene knock-down effect on PMD, taking variability across all replicates into account. A large absolute SSMD* value meant a strong and reproducible across-replicate effect on PMD induced in infected cells. SSMD* values were used for hit selection and classification. The confirmatory screen validated 72 putative host factors whose corresponding siRNAs showed an SSMD* value ≥ 2 upon infection with H37Rv-DsRed (Figure 4B).

**FIGURE 4.**
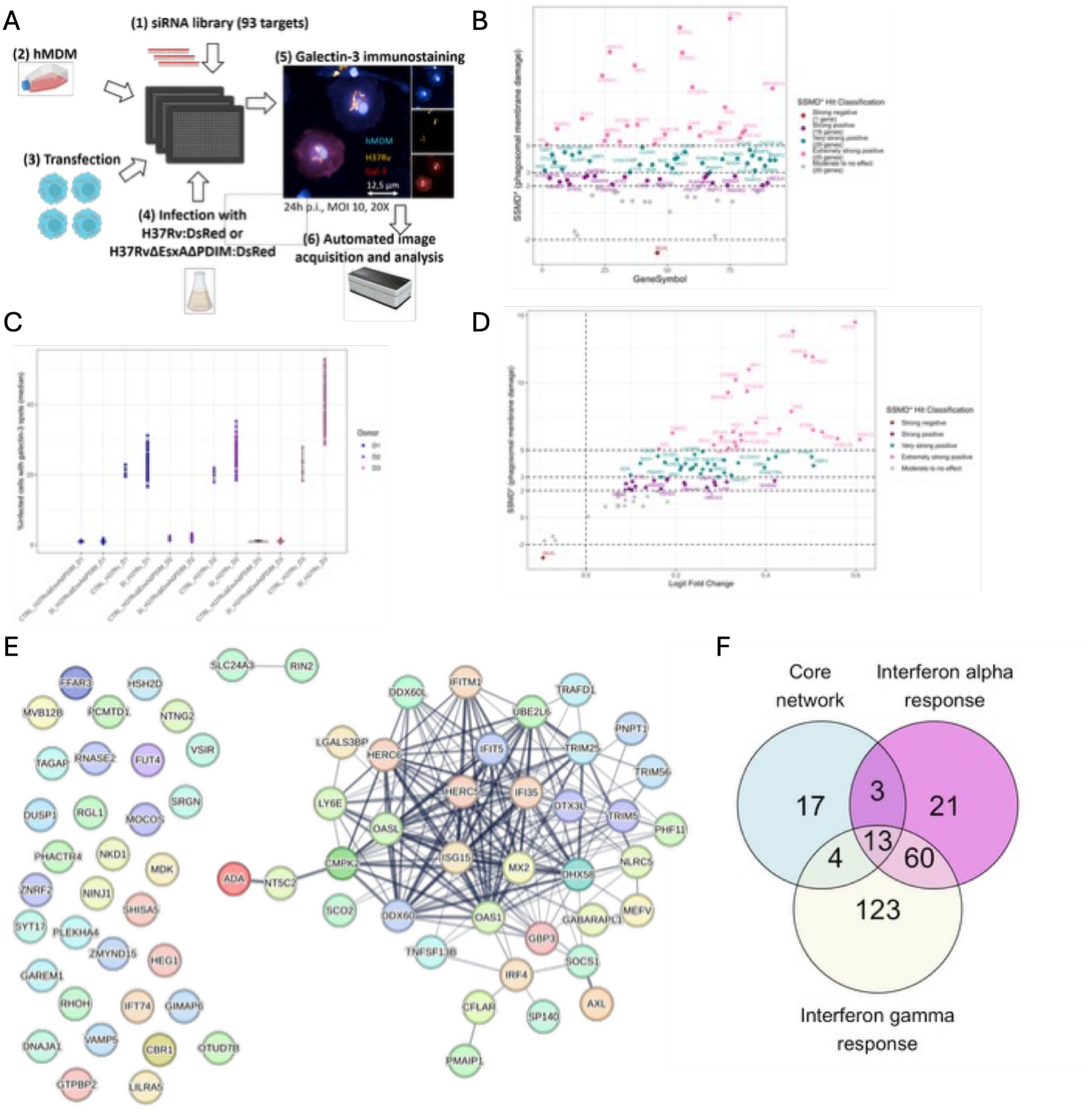
A host interferon-stimulated gene network restricts phagosomal membrane damage during Mtb infection of human macrophages. **(A)** Experimental design of the confirmatory screening assay. hMDMs were generated from 3 healthy male donors. Cells were transfected with siRNAs from our screening library (93 host targets, each addressed by a SMARTpool of four ON-TARGETplus siRNAs) for 2 days. A non-targeting siRNA (scramble) served as the negative control. Cells were infected on the third day with H37Rv:DsRed or H37RvΔEsxAΔPDIM:DsRed at an MOI of 10 for 24 h before fixation, Galectin-3 immunostaining, and fluorescence image acquisition. Automated image analysis was performed using the image analysis pipeline developed for the Galectin-3 assay. Quality control and hit selection were performed using the SSMD* parameter. Each siRNA was tested in triplicate per donor. Created with BioRender. **(B)** SSMD* values for each tested siRNA in the confirmatory screen upon infection with H37Rv:DsRed. siRNAs were classified according to their SSMD* values upon infection with H37Rv:DsRed. Each dot represents the SSMD* value associated with an siRNA. Dot color indicates hit classification: red: strong negative; purple: strong positive; blue: very strong positive; pink: extremely strong positive; grey: moderate to no effect. **(C)** H37RvΔEsxAΔPDIM does not induce PMD upon host cell gene silencing. Violin plot showing the percentage of infected cells displaying Galectin-3 spots per siRNA, infection condition and donor. Each dot represents the median of the percentage across replicates for a given siRNA. Color indicates the donor. The confirmatory screen was performed with hMDMs from 3 donors infected with H37Rv:DsRed and H37RvΔEsxAΔPDIM:DsRed. 5 replicates per siRNA per donor per infection condition, in a single screening run. **(D)** STRING network analysis revealed a core network of interferon-stimulated genes. The 72 screen hits were analyzed in STRING v12.0 (Szklarczyk et al., 2023) against the *Homo sapiens* reference database with an interaction score cutoff ≥ 0.400. 189 functional associations were predicted (protein-protein interaction enrichment *p* < 1 × 10⁻¹⁶). A core network of 37 genes accounted for 188 of the 189 edges. Two genes formed a separate connected pair and 33 genes were disconnected from the network. Edge thickness reflects the STRING confidence score. **(E)** Overlap between our screening hit, the IFN alpha response and the IFN gamma response. Venn diagram representing the overlap between our screening hit (blue), the IFN alpha response pathway (purple) from the Hallmark gene set collection (MSigDB) and IFN gamma response pathway (beige) from the Hallmark gene set collection (MSigDB). The overlap with the IFN alpha response pathway represents 16 genes, corresponding to 43% of the core network. Hypergeometric test, p-value = 5.29×10^-35^. The overlap with the IFN gamma response pathway represents 17 genes, corresponding to 46% of the core network. Hypergeometric test, p-value = 4.52×10^-32^

We then investigated whether gene knock-down of selected candidates affected PMD upon infection with H37RvΔEsxAΔPDIM. As this strain does not induce PMD, any observed effect would indicate either direct interference with the galectin-3 readout or a knock-down-induced sensitization of the cells; in either case, the corresponding gene would not be PMD-specific. Since we observed no effect on PMD upon infection with this strain, in contrast to infection with H37Rv:DsRed, we concluded that the 72 identified host factors were specific to PMD (Figure 4C).

Then we wanted to prioritize the strongest and most reproducible hits effecting PMD as measured by the Galectin-3 assay. To do so, we created a dual-flashlight plot as described by (Zhang et al., 2011). Briefly, for each host factor, we plotted the SSMD* value versus the logit fold change of PMD induction as measured by the Galectin-3 assay upon gene knock-down and infection with WT H37Rv (Figure 4D). This dual-flashlight plot allows to discriminate between strong and reproducible hits (large logit fold change and large SSMD*), strong but inconsistent hits (large logit fold change and small SSMD*), and weak but highly consistent hits (small logit fold change and large SSMD*).

### Interferon-stimulated genes are potential effectors in host cell defence to PMD

To gain insight into the functional organization of the 72 validated screening hits, we performed protein-protein interaction network analysis using STRING against the *Homo sapiens* reference database. This analysis revealed 189 predicted functional associations (protein-protein Interaction, enrichment *p* <1×10⁻¹⁶) (Figure 3A). The network had an average node degree of 5.25 and an average local clustering coefficient of 0.387. Interestingly, we observed that 37 genes clustered in a dense network and accounted for 188 of the 189 observed associations, while 2 genes formed a connected pair and 33 genes were disconnected from the network (Figure 4E). This subnetwork of 37 genes is hereafter referred to as the core network. These findings indicate that hits forming the core network are likely functionally associated, whereas the remaining genes likely act independently or through yet-undescribed pathways.

We noticed that the core network contained several genes involved in antiviral immunity and/or IFN response, such as *ISG15* and *NLRC5*. This prompted us to investigate the overlap between genes included in the core network and the IFN response pathway from the Hallmark gene set collection (MSigDB). Strikingly, both the interferon alpha and interferon gamma response pathways were significantly enriched: 16 genes (43% of the core network) overlapped with the interferon alpha response pathway (hypergeometric test, p-value = 7.2×10^-44^; Figure 4F), and 17 genes (46%) overlapped with the interferon gamma response pathway (hypergeometric test, *p* = 4.52×10^-32^) (Figure 4F). We concluded that the core network is enriched for ISGs, suggesting that these genes are potential effectors in host cell defense against PMD.

## Discussion

This study aimed to identify host factors involved in PMD induced by Mtb infection. Given that bacterial factors essential for triggering this phenomenon have already been identified and characterized (Augenstreich et al., 2017; Barczak et al., 2017; Quigley et al., 2017), we hypothesized that comparative infection experiments using both WT Mtb and recombinant Mtb strains deficient in these factors would elicit host cell responses that differed in relation to PMD induction and thereby allowed the identification of host factors involved in PMD and/or PMD repair. Based on this hypothesis, we set up a study using targeted qPCR as well as genome-wide RNA-seq approaches to investigate the transcriptional responses in human monocyte-derived macrophages that were infected with WT or selected mutant Mtb strains or left non-infected. Differential analysis of data from infected and non-infected cells identified 3.410 differentially expressed genes during H37Rv infection, compared to 2.220, 1.814, and 2.199 for H37RvΔESX-1, H37RvΔPDIM, and H37RvΔEsxAΔPDIM, respectively, indicating a strong, strain-dependent effect.

Moreover, a gene-set enrichment analysis undertaken on the obtained RNA-seq dataset using the MSigDB Hallmark gene set collection, demonstrated strain-dependent differential enrichment of the interferon-α and γ response pathways, with the lowest enrichment for H37RvΔEsxAΔPDIM, consistent with the reported requirement of PDIM for induction of interferon induced genes (Barczak et al., 2017). However, this analysis also demonstrated comparable enrichment of pattern recognition receptor-dependent and cytokine-driven inflammatory programs across all strains, indicating comparable inflammation induction by WT and deletion mutant Mtb strains (Figure 3). Since induction of inflammatory programs was preserved across all tested strains, the above-described reduced enrichment of IFN pathways thus does not seem to be linked to the attenuated virulence phenotype of the mutant strains but instead might reflect the specific absence of PMD-dependent cytosolic sensing. However, the finding that IFN-α responses were strongly induced by WT H37Rv but minimal during infection with H37RvΔEsxAΔPDIM, we assumed that in contrast to the WT H37Rv strain the double deletion mutant did not induce PMD, which was later also formally validated via a galectin-3 immunostaining analysis.

In consequence, we decided to focus the remainder of the project on the comparison between WT and the double-deletion mutant strain. Analysis of the transcriptome data from these two strains revealed 699 differently expressed genes, from which we then selected the 280 most strongly induced by WT H37Rv to establish our siRNA screening set. This host-cell gene silencing approach identified 72 host factors potentially involved in PMD out of 280 silenced genes tested. Silencing of these genes increased galectin-3 recruitment with WT H37Rv but not with H37RvΔEsxAΔPDIM, suggesting that this increased recruitment was PMD-dependent. It should be mentioned, however, that our screening assay relied on siRNA-mediated silencing, whose knock-down efficiency depends on the target gene. siRNA silencing may fail to deplete the protein, for instance for proteins with a long half-life, and siRNA uptake is heterogeneous across the cell population (Hao et al. 2013). Consequently, we cannot exclude that some targets were not sufficiently silenced, meaning that the absence of a phenotype may under certain conditions reflect failed silencing rather than a lack of involvement in PMD. This finding could for example explain why NRAMP1, previously identified by our team as involved in PMD (Simeone et al., 2015), was not recovered as a hit in the siRNA screen. Furthermore, siRNAs can repress unintended transcripts, generating off-target effects, and can trigger innate immune signaling, including type I IFN signaling (Judge et al., 2005). To limit these effects, each gene was silenced with a SMARTpool of four ON-TARGETplus siRNAs (Dharmacon), which are chemically modified to reduce off-target silencing (Irbe 2017). Regarding type I IFN, hits were defined relative to cells transfected with a non-targeting siRNA, normalizing the effects of siRNA transfection itself. Most importantly, since siRNA artifacts would occur regardless of the strain, whereas our hits were specific to H37Rv, these hits are unlikely to reflect siRNA artifacts.

Our screening hits reveal novel insights into the host cell response to PMD. Several hits were previously described in the context of TB but without evidence of a link with PMD. SP140, for example, is a transcriptional regulator induced by type I IFN and IFN-γ that modulates inflammatory gene expression in Mtb-infected macrophages, and SP140-deficient mice are hypersusceptible to Mtb infection (Nakamura et al., 2024).

Other hits point directly toward PMD-related processes. VAMP5 is a plasma membrane SNARE that regulates phagosome maturation in macrophages (Sakurai et al., 2024). RIN2 is a guanine nucleotide exchange factor for Rab5 (Sandri et al., 2012), a key regulator of early phagosome maturation (Kitano et al., 2008). Notably, arrest at the Rab5-positive stage is a hallmark of mycobacterial phagosomes (Via et al., 1997). These hits highlight the link between PMD and host cell trafficking, consistent with the identification of VPS18, a member of the HOPS and CORVET trafficking complexes (Jani et al., 2025).

We also identified hits connected to autophagy. GABARAPL1 is an ATG8-family protein involved in autophagosome formation, and Mtb phagosome damage has been shown to trigger ATG8/LC3 lipidation in human macrophages (Chen et al., 2025). Moreover, GIMAP6 is a regulator of autophagy (Yao et al., 2022). The membrane repair machinery is likewise represented: MVB12B is a subunit of the ESCRT machinery (Tsunematsu et al., 2010), which is recruited to damaged Mtb phagosomes to mediate endomembrane repair (Mittal et al., 2018). NINJ1 is an executioner of plasma membrane rupture during lytic cell death (Bernard & Hartenian, 2026; Weerasinghe et al., 2026), whose recovery highlights the link between PMD and subsequent host cell death. Together, the recovery of trafficking, autophagy, and membrane-repair genes suggests that PMD is integrated within a broader trafficking and membrane-remodeling network. Among these, LGALS3BP stands apart because of its direct connection to our readout, as it was originally identified as a Galectin-3-binding protein (Koths et al., 1993). Although a direct effect on Galectin-3 recruitment cannot be excluded, the absence of a phenotype upon infection with H37RvΔEsxAΔPDIM argues that LGALS3BP acts on PMD directly. Since Galectin-3 itself restricts Mtb replication (Dagan et al., 2026), LGALS3BP may link Galectin-3-dependent antibacterial control to phagosomal damage.

The most striking feature of the hits, however, is the strong enrichment of interferon stimulated genes. STRING network analysis identified a significant overrepresentation of interferon stimulated genes among the 72 hits, and this selection of ISG was the only functional cluster that emerged. This pattern suggests that the concerned ISG products might act in a coordinated pathway, whereas the remaining other hits might act through independent or yet-undescribed pathways. The enrichment in ISG was unexpected as they are classically described as consequences of PMD through the cGAS-STING pathway (Collins et al., 2015; Wassermann et al., 2015; Watson et al., 2015), and in human macrophages, induction of several interferon stimulated genes upon Mtb infection is type I IFN-dependent (Lee & Nathan, 2024). Moreover, type I IFN is generally depicted as detrimental in human TB (Moreira-Teixeira et al., 2018), and virulent strains, such as the Beijing linage 2 clinical isolate HN878, induce more type I IFN than other Mtb strains (Manca et al., 2001). We report here that in addition to being induced by PMD, ISGs may also act as effectors protecting host cells against this damage. Although ISGs are classically antiviral effectors, several of their products have documented activities at host endomembranes and against intracellular bacteria. IFITM1 is a transmembrane protein whose antiviral activity relies on altering membrane properties (Marceau & Braibant, 2024), and IFITM1 restricts Mtb growth in macrophages (Ranjbar et al., 2015). GBP3 belongs to a family of IFN-inducible GTPases that target pathogen-containing vacuoles (Coers, 2017), and Mtb evades GBP-mediated host defense through ESX-1 (Olive et al., 2023). TRIM56 is an E3 ubiquitin ligase that monoubiquitinates cGAS, enhancing cGAMP production (Seo et al., 2018). In line with our hypothesis, TRIM56 silencing could lower cGAS activity, and thus ISG output and protection. The recovery of the ISGylation enzymes UBE2L6, HERC5, and HERC6 points toward ISG15 conjugation as another process potentially involved in PMD: ISGylated proteins accumulate during Mtb infection, and mice unable to perform this modification are more susceptible to disease (Kimmey et al., 2017). Consistently, human ISG15 deficiency predisposes to mycobacterial disease (Bogunovic et al., 2012).

We report here that ISGs are defensive effectors protecting host cells against PMD. Although certain ISGs are specific to either type I or type II IFN, several are induced by both type I and type II IFN. As PMD directly induces type I IFN though the cGAS-STING axis, ISGs may then be induced as the host cell defense mechanisms. However, type I IFN is best known as a driver of TB pathogenesis (Moreira-Teixeira et al., 2018), owing to its suppression of protective IL-1 and IFN-γ responses (Mayer-Barber et al., 2014; Teles et al., 2013) as well as driver of macrophage death (Lee & Nathan 2024). At the cellular level, however, PMD triggers the production of IL-1β through inflammasome activation and type I IFN through cGAS-STING signaling (Wassermann et al., 2015). Moreover, type I IFN limits IL-1β production in human macrophages (Novikov et al., 2011). Despite these immunomodulatory properties, we propose that type I IFN could be protective against PMD through ISG induction.

IFN-γ is essential for host defense in TB, as inherited defects in the IFN-γ signaling axis is linked to Mendelian susceptibility to mycobacterial disease (Newport et al., 1996). However, how IFN-γ restricts Mtb at the cellular level in human macrophages remains incompletely defined, and its mechanisms of action differ considerably between human and mice (Fernandez et al., 2025). Notably, human macrophages themselves can produce IFN-γ upon Mtb infection in an IL-12-dependent manner (Fenton et al., 1997; Robinson et al., 2010), although the precise mechanisms and whether this production is linked to PMD remains to be investigated. Nonetheless, we propose that IFN-γ-induced ISGs, like those induced by type I IFN, function as cellular defenses protecting host cells against PMD.

In conclusion, our study highlights the implication of selected interferon stimulated genes in PMD-associated pathways. As seen from transcriptome and even more importantly from siRNA-based host gene silencing studies, the silencing of selected interferon stimulated genes had a strong positive effect on PMD occurring under infection condition, meaning that the expression of such genes under normal (non-silenced) conditions contributed to the control/reduction of PMD, which suggests that interferon stimulated genes are both involved in cause and consequences of PMD, a knowledge which opens new avenues of research for dissecting the impact of the individual genes.

## Acknowledgments

This work was supported by grants the Programme Transverse de Recherche (PTR) from the Institut Pasteur (grant PTR430-21 to R.S.) and the Agence National de Recherche (ANR-10-LABX-62-IBEID to R.B.). The Biomics plateform is supported by France Génomique (ANR-10-INBS-09) and IBISA. We acknowledge the use of the UtechS PBI, member of the national infrastructure France-BioImaging (https://ror.org/01y7vt929) supported by the French National Research Agency (ANR-24-INBS-0005 FBI BIOGEN), the Region Ile de France (DIM1HEALTH) and the GIS IBiSA.

We thank Yakov Vitrenko and Marc Monot (Biomics Platform, C2RT, Institut Pasteur, Paris, France) for processing the RNA sequencing.

## Materials &Methods

### Bacterial strains and growth conditions

Several mycobacterial strains were used: *Mycobacterium tuberculosis* H37Rv (Mtb) (Cole, 1998), H37Rv expressing DsRed protein (Simeone 2012), *Mycobacterium tuberculosis* H37Rv deleted for the ESX-1 region (Hsu 2001) (ΔESX-1), ΔESX-1 Mtb expressing DsRed protein (ΔESX-1-DsRed) (this study), H37Rv deleted for the *mas* gene (PMM210) (kindly gift from Dr. Chrisitan Chalut / Augenstreich et al., 2017), PMM210 expressing DsRed protein (this study), H37Rv deleted for both *mas* and *esxA* genes (PMM257) (kindly gift from Dr. Chrisitan Chalut from IPBS at Toulouse, France), PMM257 expressing DsRed protein (this study). Mycobacterial strains were grown in 7H9 liquid medium complemented with Albumin Dextrose and Catalase (ADC, Difco), 0.05% tween 80 and propionate 0,1mM (Sigma) when needed or on 7H11 solid medium complemented with Oleic Acid-Albumin-Dextrose-Catalase (OADC, Difco) at 37°C. If required, the media were supplemented with 50µg/ml hygromycin or 20µg/ml kanamycin.

### VAN10-P assay

The PDIM production has been tested using the VAN10-P assay developed in the group of Berney (Mulholland et al., 2024). Bacteria were cultured at 37 °C in liquid 7H9 medium supplemented with 10% (v/v) oleic acid-albumin-dextrose-catalase (OADC, Difco Laboratories) and 0.05% (v/v) tyloxapol. Media of PDIM-positive strains was supplemented with 0.1 mM propionate. All cultures were grown to exponential phase, then diluted to an OD600 of 0.01 in 7H9 medium containing OADC, tyloxapol, 0.1 mM propionate, with (VAN10) or without (VAN0) 10 µg ml−1 vancomycin. OD600 was measured after 10 days. Relative growth in VAN10 was calculated compared to VAN0 (VAN10 OD600/ VAN0 OD600× 100, expressed as VAN10 growth (%)).

### Genomic DNA

Mycobacterial genomic DNA was isolated by bead-beating and ethanol precipitation as described previously (Pawlik 2013). Bacterial Genome Sequencing was performed at the OMICs core facility at the IP using Oxford Nanopore Technology with custom analysis and annotation.

### Human monocyte-derived macrophages (hMDM)

Blood samples from healthy donors were obtained from the Etablissement Français du Sang (EFS) under an agreement with Institut Pasteur. Anonymous healthy donors signed written informed consent to donate their blood for research purposes.

Peripheral blood mononuclear cells (PBMCs) were isolated from buffy coats by density-gradient centrifugation using lymphocyte separation medium (Eurobio). CD14+ monocytes were purified by positive selection using microbeads coupled to an anti-CD14 antibody (Miltenyi Biotec) and MACS columns. For differentiation in hMDM, cells were cultured at 37°C and 5% CO_2_ in RPMI-1640 medium (Gibco) supplemented with 10% heat-inactivated fetal bovine serum (FBS; Dutscher), 2 mM L-glutamine (Gibco) and 20 ng ml^−1^ M-CSF (Miltenyi Biotec). This culture medium is defined as RPMI medium and was renewed every two days. After differentiation, hMDM were incubated at 37°C and 5% CO_2_ for 15 minutes in PBS containing 2 mM ethylenediaminetetraacetic acid (EDTA) before harvesting and counting. Where indicated, hMDM were gently detached with a cell scraper prior to harvesting.

### Quantitative reverse transcription PCR (RT-qPCR)

hMDM were generated from 4 healthy donors. After 6 days of differentiation, cells were seeded into 6-wells plates at 1.5×10e6 cells per well and infected the next day with the indicated strains at an MOI of 5 for 24 hours. Total RNAs from each condition was extracted using TRIzol reagent (Invitrogen) and purified using RNeasy columns (Qiagen). RNA integrity of each sample was assessed using the Agilent 2100 Bioanalyzer (Agilent Technologies). Absence of contaminating DNA was assessed by Qubit DNA quantification assay (Invitrogen). Only samples with RNA integrity number (RIN) >8 were selected for downstream analysis. Total RNA was reverse transcribed into cDNA using SuperScript IV Reverse Transcriptase (Invitrogen). Amplification of cDNA was performed using Power SYBR Green PCR Master Mix (Applied Biosystems) in a StepOnePlus Real-Time PCR System (Applied Biosystems). Standard curves were constructed using 2-fold dilutions of cDNA as PCR templates. Based on the Ct values obtained, a linear regression line was plotted and the resulting equation was used to calculate amplification efficiency. Each sample was tested in duplicate and negative controls were included in each experiment to exclude non-specific amplification and genomic DNA contamination. Melt curve analysis was performed to ensure that only one amplification product was produced. RPS13 was used as a housekeeping gene and the ΔΔCt method was used to calculate relative gene expression. Primer sequences are detailed in Table X.

## RNA sequencing

hMDM were generated from 6 healthy donors, 3 males and 3 females. After 6 days of differentiation, cells were seeded into 6-wells plates at 1.5×10e6 cells per well and infected the next day with the indicated strains at an MOI of 5 for 24 hours. Total RNAs from each condition were extracted using TRIzol reagent (Invitrogen) and purified using RNeasy columns (Qiagen). RNA integrity of each sample was assessed using the Agilent 2100 Bioanalyzer (Agilent Technologies). Absence of contaminating DNA was assessed by Qubit DNA quantification assay (Invitrogen). Only samples with RNA integrity number (RIN) >8 were selected for downstream analysis.

### Gene expression profiling

RNA extracts were processed using the Illumina Stranded mRNA Prep Kit for Illumina and libraries were sequenced using an Illumina NovaSeq X device to generate 100-bp strand-specific paired-end reads. Read pairs were mapped against the primary assembly of the human genome hg38 using STAR v2.7.10b (Dobin et al. 2013) (parameters: --sjdbOverhang 99; --outSAMtype BAM SortedByCoordinate; --outSAMunmapped Within; --outMultimapperOrder Random; --outSAMattributes NH HI AS nM NM MD MC). The primary comprehensive gene model from the GENCODE v37, excluding pseudogenes and small non-coding RNA genes, was used as reference annotation (--sjdbGTFfile). Read pairs mapped on gene exon features were counted using featureCounts v2.0.4 (Liao et al. 2014) (parameters: -p; --countReadPairs; -B; --primary; -C; -s 2). Principal Component Analysis (PCA) was performed using the R function prcomp on the 500 most variable genes determined from gene counts transformed by the variance-stabilizing method with DESeq2 v1.38.3 (Love et al. 2014). Differential expression analysis of gene counts was performed using DESeq2 v1.38.3 (Love et al. 2014) with a false-discovery rate (FDR, alpha) of 0.05. To investigate the potential sex effect of donors, the following design formula was used: ∼Sex + Condition + Sex:Condition + Donor.n + Sex:Donor.n, where Sex distinguished male and female donors, Condition depicted the different conditions of infection, and Donor.n corresponded to a nested variable encompassing two donors of different sex from distinct experimental batches. To determine the effects associated with each condition of infection, differential expression analysis was performed using a log2 fold change threshold (lfcThreshold) of 0.25, a base mean ≥1 and the design ∼Condition + Donor, to correct for the variability due to the donor effect. Computed log2 fold changes were shrunken using the ashr method (Stephens 2017) and genes with an adjusted p-value < 0.05 were considered as differentially expressed.

### Pathway analysis

Gene-Set Enrichment Analysis and Over-Representation Analysis (ORA) were performed using WebGestaltR on the Hallmark gene set collection (MSigDB) and the Gene Ontology Biological Process database (Liberzon et al. 2015; Ashburner et al. 2000). For ORA, all the genes used for the differential expression analysis were used as the reference gene set. Significance was defined as FDR < 0.05.

## Galectin-3 immunostaining

### Infection and immunofluorescence

hMDM were generated from 5 healthy donors. After 5 days of differentiation, cells were seeded into 384-well plates (PhenoPlate, Revvity) at 2×10e4 cells, briefly centrifuged, and incubated 2 days at 37°C 5% CO2. Cells were infected with the indicated strains at an MOI of 10 for 24 h. Cells were fixed in the dark at room temperature for 1 h with 4% paraformaldehyde in PBS supplemented with 0.06 M sucrose, then quenched with 50 mM NH4Cl in PBS for 5 min at room temperature followed by washing with PBS. Cells were simultaneously permeabilized and blocked with 0.3% Triton X-100 and 5% FBS in PBS for 30 min before primary antibody staining. Anti-Galectin-3 antibody and matched isotype control were diluted in PBS with 5% FBS to 1 µg ml−1 and incubated for 1 h at room temperature. Cells were then washed 3 times with PBS, incubated for 15 min with HCS CellMask Blue stain (2 µg ml−1, Invitrogen) and DAPI (X), washed with PBS, sealed and stored at 4°C protected from light until image acquisition.

### Image acquisition

Images were acquired with an Opera Phenix Plus microscope (Revvity), running on Harmony v5.23, in spinning-disk confocal mode, with a 20x/NA 1.0 water-immersion objective. Fluorophores were visualized as follows (excitation lasers/emission filters, in nm): DAPI/CellMask Blue (405/435-480), DsRed-expressing bacteria (561/570-630), Alexa fluor 647-stained Gal3 (640/650-760), with simultaneous acquisition of DAPI and Galectin-3. Nine fields of view (FoV) per well were imaged, representing 36% of the whole well.

### Image analysis

Images were analysed with Signal Image Artist (SImA, Revvity, v1.5.1). Each FoV was analysed separately. Briefly, cells were segmented based on the DAPI/CellMask Blue signals, and only cells not touching any image border were kept for further analysis. Intracellular bacterial loads and Gal-3 spots were identified. Then, infected and non-infected subpopulations were created to relate Gal-3 spots to the infection state. Lastly, since dying or detaching cells are usually smaller and with a small cytoplasm, we removed from the analysis all cells wherein nucleus represented more than a quarter of the whole cell area. Several features were extracted from the analysis sequence, including cell number, the percentage of cell infected, the percentage of infected cells containing Gal-3 spots, and the bacterial area within infected cells. Mean values per well were processed further for analysis.

## High-content screening

### siRNA library

SMARTpool ON-TARGETplus siRNAs were purchased from Dharmacon. siRNA libraries were resuspended in 12.5 µL of siRNA buffer (Dharmacon) to a final concentration of 20 µM and transferred to an Echo-compatible 384-well plate and stored at −80°C. siRNAs were transferred into 384-well plates (PhenoPlate, Revvity). Echo Cherry Pick software was used to program the Echo 550 Acoustic Liquid Handler (Beckman Coulter). The software was programmed using CSV (comma-separated values) files containing machine-readable instructions: including the source well (containing samples and controls) and the volume to be transferred to reach the target concentration (50 nM). After transfer, plates were stored at −20°C before the screening assay.

### Primary siRNA screen

hMDM were generated from 3 healthy male donors aged 31-42 years. siRNA silencing was performed using a protocol adapted from (Queval et al., 2017). Briefly, after 5 days of differentiation, hMDM were reverse transfected into 384-well plates (PhenoPlate, Revvity) at 2×10e4 cells per well using HiPerFect transfection reagent (Qiagen). Three technical replicates per donor were distributed in three different plates. Library siRNAs were used at 50 nM for screening conditions; control conditions were transfected with a 50 nM pool of non-targeting siRNA (scramble, Dharmacon). Plates were briefly centrifuged, and transfected cells were incubated for 2 days at 37°C and 5% CO_2_ in RPMI medium before infection with Mtb strains at an MOI of 10. Screening conditions were infected with H37Rv:DsRed and control conditions were infected either with H37Rv:DsRed (positive galectin-3 control, 14 replicates per donor) or H37RvΔEsxAΔPDIM:DsRed (negative galectin-3 control, 14 replicates per donor). After 24 h of infection, galectin-3 immunostaining, image acquisition, and image analysis were performed as described in the galectin-3 immunostaining section above. The experimental design is represented in Figure suppl XX.

### Confirmatory siRNA screen

hMDM were generated from 3 healthy female donors aged 30-32 years. siRNA silencing was performed as described for the primary screen, but 5 technical replicates within the same plate per siRNA per donor per infection condition were assessed. Cells were infected with the indicated Mtb strains at an MOI of 10 for 24 hours. Library siRNAs were tested against both H37Rv:DsRed and H37RvΔEsxAΔPDIM:DsRed. Control conditions were transfected with scramble siRNA and infected either with H37Rv:DsRed (positive galectin-3 control, 14 replicates per donor) or H37RvΔEsxAΔPDIM:DsRed (negative galectin-3 control, 14 replicates per donor). After 24 h of infection, galectin-3 immunostaining, image acquisition, and image analysis were performed as described in the galectin-3 immunostaining section above.

### Screening data analysis

To take into account the internal controls and the technical replicates across plates, we chose the paired Robust Strictly Standardized Mean Difference (SSMD*) for hit selection and quality control (QC), as described by (Zhang et al., 2011). Briefly, data transformation was applied (percentages were transformed as Logit (log((value + cst) / (1 - value + cst)) with introduction of a small constant cst of 0.01 to avoid division by 0 and aberrant values and counts as Log2. The median of controls per plate was calculated to obtain the fold-change (Log Fold Change, LFC) for each siRNA. For the primary screening, three technical replicates per donor were distributed in three different plates, and three donors were assessed. Median of LFCs across technical replicates, then biological replicates (LFC_median_), and Median Absolute Deviation (MAD) of the median reference control LFCs (MAD_ctrl_) were calculated to apply the SSMD* formula:

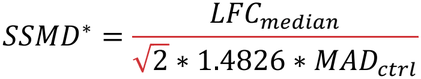

QC was performed for each plate based on the positive and negative controls (median values and corresponding MADs), with a constant ε= 1e-6 added to the denominator to prevent dividing per 0:

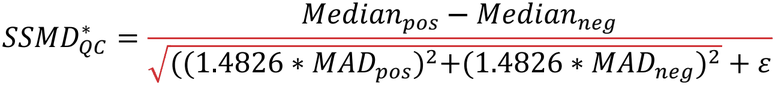

A siRNA was considered a hit when its SSMD* was ≥ 2. All plates passed the QC with a SSMD_QC_* ≥1.65 for our readouts of interest.

For the confirmatory screening, five technical replicates within the same plate, per donor, were done, and three donors were assessed. MADs per siRNA were hence calculated to adjust the SSMD* formula for hit selection, called here SSMD_mod_*: MAD_ctrl_ was replaced by a moderated MAD (MAD_mod_) to consider siRNA variability, with MAD_mod_ = 0.5*MAD_ctrl_ + 0.5*MAD_siRNA_.

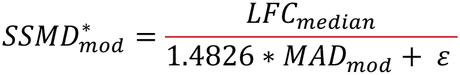

QC per plate was performed and interpreted as for the primary screening.

### STRING network analysis

The 72 Candidate genes identified in the screen were analysed for functional associations using STRING v12.0 (Szklarczyk et al., 2023) against the *homo sapiens* reference database. Screen hits were uploaded using official gene symbols, and active interaction sources included experiments, databases, text mining, co-expression, neighbourhood, gene fusion, and co-occurrence. A medium confidence cutoff (interaction score ≥ 0.400) was applied. Network parameters, including the number of nodes, edges, expected number of edges, average node degree, average local clustering coefficient, and PPI enrichment p-value, were calculated by STRING. Disconnected nodes were retained in the network representation to illustrate the proportion of hits outside the main module.

